# Science laboratory operations in secondary schools for high-quality education

**DOI:** 10.64898/2026.12.06.771758

**Authors:** Amsalu Molla Getahun, Desalegn Adis, Mekonen Mihiret

**Author notes:** Corresponding author: AmsaluMollaGetahun, Curriculum & Instruction, PhD assistance professor at Debre Tabor University, Guna-Tana Integrated Field Research and Development Center, Ethiopia,.

## Abstract

The purpose of this study was to examine the availability and adequacy of laboratory facilities. Specifically this part of the research is designed to evaluate the current implementation practices of laboratory activities, to assess the preparations and experiences of schools in implementing practical activities in line with the curriculum materials and to identify the major challenges that hinder the implementation of practical work. Convergent mixed; with qualitative approaches embedded in the quantitative parts was used. Quantitative data were collected from teachers (n = 81) and students (n = 210) through multistage, sampling techniques. Quantitative data gathering was made using a questionnaire. Qualitative data was collected from 12 purposively selected school principals and supervisors. The qualitative data gathering was using semi-structured interviews and classroom observations. The data were analyzed quantitatively using descriptive statistical techniques (rank, frequency and percentage). The qualitative data were analyzed using description and narration. The results revealed that quality education was affected by weak laboratory activities that was faced challenges associated with lack of laboratory chemical, equipment and materials. The existence of appropriate laboratory schedule was also the obstacle for implementation. Similarly, lack of student’s interest and teacher’s commitment, lack of enough laboratory technicians, lack of teachers training, absence of reward, and separate laboratory rooms in their respective rank were challenges that hinder adequate laboratory activities. The findings of this study have important implications for teachers and secondary schools to have empirical evidence about laboratory practice as one of a challenge for quality education.

## 1. Background of the study

If developing countries are to skip out of poverty, education is important to produce skilled manpower that will take part in the overall development of the nation. Quality of education is a multidimensional concept encompassing inputs (e.g., resources, teachers), processes (e.g., teaching methods), and outputs (e.g., student achievement) (Chapman & Adams, 2002). The input such as laboratory facilities has indispensable role to improve quality of education. It should be emphasized because laboratory activities are practical, not all practical activities are laboratory activities. For example, problem-solving exercises involving computer modeling or paper and pencil are practical but not as equal important as laboratory-based (Leite et al., 2013; Pozuelo-Murioz et al., 2023). By working collaboratively on scientific projects and experiments, students are able to improve their communication and interpersonal skills, as well as their ability to think critically and solve complex problems. These skills are invaluable in preparing students for future careers in fields such as science, technology, engineering, and mathematics (STEM) (Pareek, 2019; Sherif, 2020; Caballes et al., 2024; Graucallizo, 2025).

To accomplish the goal of practical activities in science, the equipment and experiments have to be carefully chosen to give students a relevant experience and the understanding. Laboratory practice can be enhanced if the activities are coming from the daily life of the students. Provision of relevant equipment and reagents is a necessary, but not sufficient condition for successful science teaching. Other factors such as the absence of trained laboratory technicians, suitability of equipment, commitments of teachers and education sector administrations distribution, etc., influence the quality of practical activities. The chalk and talk nature of secondary science education is the poor method of teaching in 21^st^ century (Tytler, 2007; Ogunmade, 2005; Gomes&Fleer, 2020).

However, recent study in Ethiopia indicated that students beginning from lower grades have serious knowledge deficits in science and mathematics. This signifies that the quality of science education in primary and secondary schools, which is critical foundations for latter educational development, is at crisis. A number of reviews and reports on secondary science education highlighted problems with engaging students’ interest in the study of science and the teaching-learning method is less inquiry-oriented, and the students less engage in practical science investigations. Therefore, this research will analyze the existing status of science laboratories, and maintenance and enhancement of their laboratory facilities to assure quality education.

Today, science laboratories implementation requires qualified, well-trained laboratory technicians, teachers and dedicated leaders; hence, assessing the resources and challenges in carrying out the science laboratory problems becomes unavoidable and necessary. Given that there has been no research conducted area to investigate the status and quality of secondary school science laboratory status. There is a need to investigate the nature of technical support, the role of technicians, the teacher’s commitment, the presence of equipped laboratory and how they are working, etc. needs empirical evidence. Thus, the following research questions were formulated to be investigated in this research:

1. What is the status of science laboratory operations in secondary schools?
2. What are the most significant challenges that deter the implementation of science laboratory activities in the secondary schools?

## 2. Theoretical and conceptual framework of the study

The researchers adopted Jerome Bruner’s constructivism theory, which holds that learning is an active process in which students build new ideas or concepts based on their existing or prior knowledge. The theory is linked to pedagogical approaches that support active learning and discovery processes, and as a result, hands-on experiences are essential for effective learning because students must do something while learning. Teachers should try to encourage students to discover principles on their own, and science teachers can do this by providing practical activities in the laboratory. Different laboratory experiences expose students to hands-on activities, which allow them to actively participate in the learning process (Takaya, 2013).

A conceptual framework in secondary school teaching provides a structured approach to understanding and organizing educational concepts, theories, and practices within a specific context. It serves as a guide for teachers to develop their instructional strategies, curriculum design, assessment methods, and classroom management techniques. By grounding their work in a solid theoretical foundation, educators can effectively address the diverse needs of students, promote critical thinking skills, facilitate meaningful learning experiences, and enhance overall student achievement. Key elements of a conceptual framework may include philosophical beliefs about education, psychological theories of learning, and pedagogical approaches to instruction, socio-cultural perspectives on teaching and learning, and organizational structures within the school environment. Utilizing a comprehensive conceptual framework fosters coherence and consistency in teaching practices while promoting professional growth and development among educators (Harold et al., 2019).

However, others involve practical work and can only be taught using Science laboratory. These include acquisition of skills such as handling of apparatus, reading calibrations, observing phenomena and ability to follow procedures (manipulative skills). Also taught in the laboratory are the various process skills. The theory and the practical concepts complement each other. The theory and the practical content are therefore equally important and should be taught effectively in order to realize good results. Performance in Science depends on how well the two are done. The conceptual framework is representing diagrammatically as follow in Figure 1.

**Figure 1:**
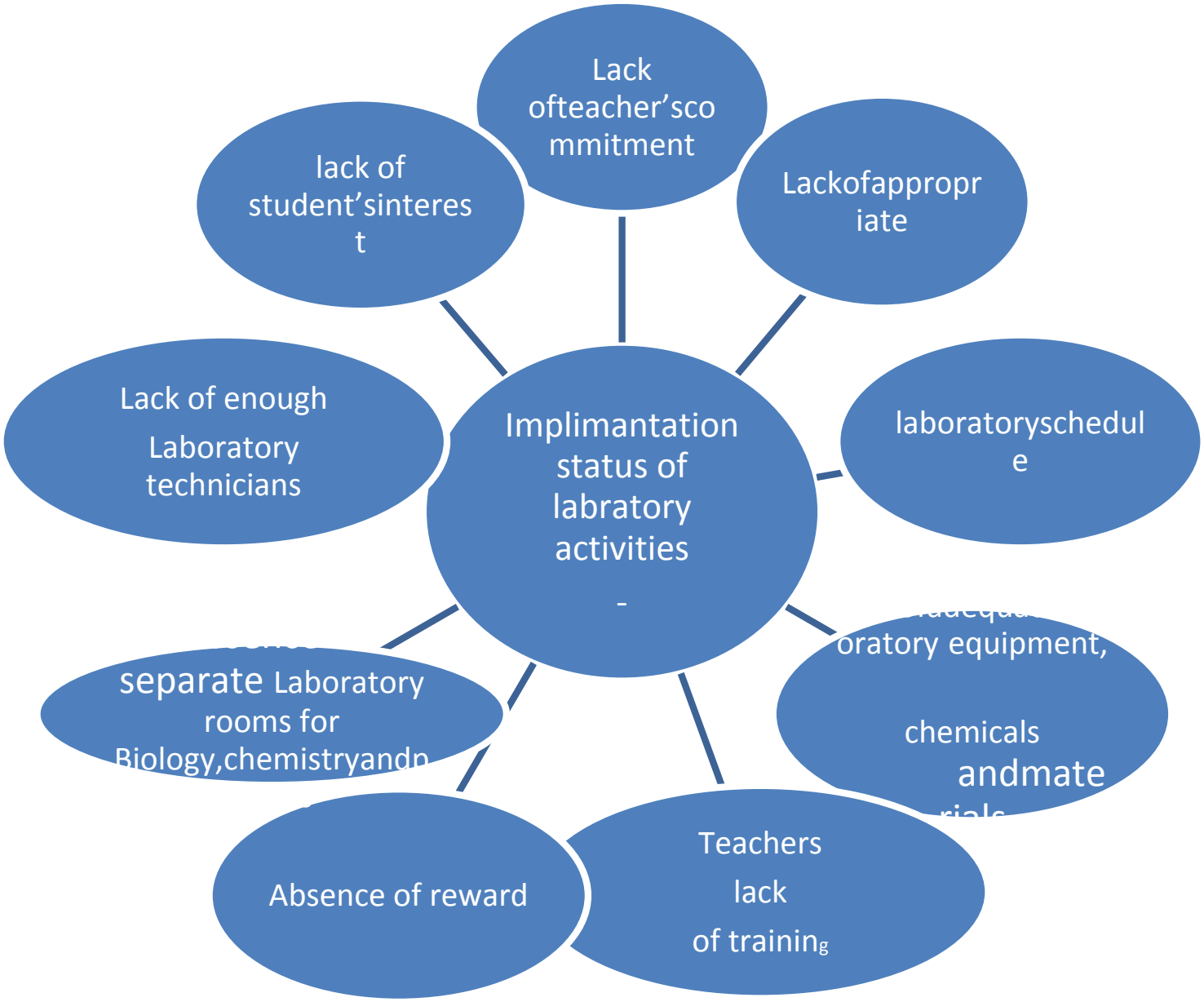
Conceptual Framework of the Study.

## 3. Methods of the study

### 3.1 Research Approach and Design

To achieve the objectives of the study, both quantitative and qualitative research approaches were employed. The design for this study was mixed, with qualitative approaches embedded in the quantitative parts. This approach helps to complement the two approaches and is essential to collecting data at a time than the explanatory or exploratory mixed sequential methods of inquiry (Creswell & Plano Clark, 2018). However to treat some of the objectives convergent parallel mixed design was employed. According to Creswell (2015), convergent parallel mixed methods is a form of mixed methods design in which the researcher converges or merges quantitative and qualitative data in order to provide a comprehensive analysis of the research problem. In this method, the researcher typically collected both forms of data at roughly the same time and then integrates the information in the interpretation of the overall results. Therefore, a side-by-side comparison approach was used in which the researcher first reported the quantitative statistical result and then discussed the qualitative findings either to confirm or disconfirm the statistical results at the level of data analysis.

### 3.2 Target population, Sample size and sampling techniques

Kothari (2004) defined the population as anything that is being considered in any subject of study. The study’s target population consists of 210 students, 6 supervisors, 6 school principals, and 81 science teachers. 303 people were thus the study’s target population.

To have a better representation of the population, 6 secondary schools in Debre Tabor Administrative City and some chosen Woreda of South Gondar Zone were chosen purposively and the respondents was chosen by using cluster random sampling technique. Yamane (1967) suggested a simplified formula for calculation of sample size from a population which is for a 95% confidence level with ±5% (0.05) precision, size of the sample should be:

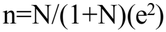

Where n is sample size, N is the population size and ***e*** is the level of precision. Accordingly using this formula, from the entire total population 172 sample sizes was chosen by using simple random sampling technique. Furthermore, interview and observational check list in each district was held with purposively chosen experts and officials.

### 3.3 Data Gathering Tools and Procedures

The study used open-ended and closed-ended questionnaires for both the students and teachers. Structured, five-point Likert-scale surveys for teachers and students were used to assess inputs, processes, and outputs. Semi-structured interviews were used with principals and education officials to explore perceptions and contextual factors. Classroom observations were employed to assess teaching practices and resource use. Before administering the instruments each group of items were prepared by the researchers and validation was done by professionals. Items to measure some of the objectives were obtained from standard tools that were adapted in Ethiopian context. Instruments which measure some other objectives were piloted with 27 respondents to ensure reliability (Cronbach’s alpha > 0.7). Focus group discussion on the existing problems in the quality of education was also made to get a firsthand, more brief and inclusive information. As a result it was possible to comment that each item would relevant to get basic information about the objectives of the study. *Moreover, the researchers utilized process consent by verbally reaffirming the voluntary nature of the study at multiple intervals. Ethical clearance and protocol approval for this study were granted by the established ethical committee in the research and publication directorate office of Debre Tabor University (Ref. No.: DTU/G/006/2024/ Approval Date: January 15, 2024). The study was started on15 January, 2024 and ends on 3, January, 2025 within one year*.

### 3.4 Data Analysis Techniques

The collected data were organized and analyzed qualitatively using narration; and quantitatively using descriptive and inferential statistics. The qualitative type of data, once collected, thematic analysis was coded and interpreted interview and observation data using by identifying recurring themes (e.g., resource scarcity, pedagogical challenges). This was analyzed through triangulation in order to increase the validity of the findings. To test the status of teachers’ competencies in knowledge, practice and engagement one sample t-test was used. Moreover, to test the effect and cause relationship between students academic performance or academic engagements of students as dependent variable with other explanatory variables like engage in academic discussion on social media, share information with classmates on social media, rely on social media for assignments, lose concentration after using social media, social media use takes time away from studying multiple linear regression was fitted. Then qualitative analysis and descriptive analysis like charts, percentages and tables was made for triangulation of the qualitative analysis results.

### 3.4 Validity and Reliability of the study

Regardless of the disciplines and methodologies used, the study’s validity and reliability are essential to every research. The information gathered ought to be true, genuine, and representative of the world. According to Mazibuko (2003), researchers want their work to be legitimate regardless of its format or goal.

Qualitative research that is acceptable, credible, reliable, and hence defensible is referred to as having validity, according to Johnson and Christensen (2011). The degree to which the researcher and participants can both understand the interpretations and concepts is what McMillan and Schumacher (2010) define as the validity of qualitative designs; the researcher and participants should be able to agree on how to describe and interpret certain experiences. The consistency of the researcher’s interaction approach, data collection, data processing, and interpretation of participant meanings from the data are all considered aspects of reliability in qualitative research (McMillan & Schumacher, 2010). According to Creswell (2015), combining several data types improves validity and reliability since the advantages of one strategy might offset the disadvantages of another.

As a result, the researcher tried using a variety of data kinds. The dependability of this study was thus demonstrated using both closed-ended and open-ended questionnaires, followed by semi-structured interviews, document analysis, and observation techniques, as well as by repeating the same questions and processes for respondents from various schools.

## 4. Results of the study

### 4.1 Demographic Features of Respondents

Participants in the study comprised principals, science teachers, students, and supervisors of secondary schools. Four significant demographic characteristics were gathered from respondent questionnaires as background information for this study. Considerations were age, sex, level of education, and overall work experience. Data for this study was gathered through questionnaires, interviews, document analysis, and observation. A total of 291 copies of the questionnaire were distributed to the respondents. Students in the six secondary schools received 210 copies of these surveys, while teachers received 81 copies. Of the surveys distributed, 293 (100%) were filled out and promptly returned.

As an additional source of information for the study, key informants, principals and supervisors were interviewed because they had firsthand knowledge of the teaching-learning process. Most school principals and instructors have a BEd or BSc degree or higher and have expertise in their roles.

### 4.2. The status of secondary schools laboratory practice

The assessment of whether or not a separate room for biology, chemistry, and physics laboratory work exists, the quality of science lab buildings and furniture, the laboratory’s current state in terms of having chemicals, equipment, and reagents as listed in the students’ textbook, and the timetable for lab sessions conducted in the study area are all covered in this section.

All teachers and students as shown in **Table 1**, item1 responded that there were distinct laboratory rooms for biology, chemistry, and physics laboratory activities (100%). Therefore, the researcher’s observational results also verified that all of the schools in the study area had distinct laboratory spaces for the three science courses, and that various departments practiced in their respective labs. According to item 2 above, 2 (2.47%) of the teachers and 38 (18.1%) of the students who responded thought the school laboratory building and furnishings were of very good quality. However, 49 (60.49%) of teachers and 104 (49.52%) of students rated the quality of their laboratory buildings and furniture as bad, while 26 (32.1%) of teachers and 45 (21.43%) of students replied as good. Finally, 23 students (10.95%) and 4 teachers (4.94%) responded that it was of low quality.

**Table 1.** Implementation Status of Laboratory Activities.

| S. N | Item | Response | Science teachers |  | Students |  |
|  |  |  | f | % | f | % |
|---|---|---|---|---|---|---|
| 1 | Is there a separate room for biology, chemistry and physics laboratory works in your school? | Yes | 81 | 100 | 210 | 100 |
|  |  | No | 0 | 0 | 0 | 0 |
| 2 | To what extent your school science laboratory buildings and furniture has quality | Very good | 2 | 2.47 | 38 | 18.10 |
|  |  | Good | 26 | 32.10 | 45 | 21.43 |
|  |  | Un satisfactory | 49 | 60.49 | 104 | 49.52 |
|  |  | Poor | 4 | 4.94 | 23 | 10.95 |
| 3 | Does your school science laboratory well equipped with chemicals, apparatus and reagents as cited in the student textbook? | Yes | 57 | 71.37 | 163 | 77.62 |
|  |  | No | 24 | 28.63 | 47 | 22.38 |
| 4 | When is lab session carried out in your school? | In its regular period(class) | - | - | - | - |
|  |  | In opposite shift as make up class | 67 | 82.72 | 184 | 87.62 |
|  |  | Has no regular schedule | 14 | 17.28 | 19 | 12.38 |

**Table Sources: Own survey, on 12/ 6/ 2025) Key: f=frequency**

Most school administrators who answered interview questions said that their laboratory buildings and furniture were of poor quality and that some schools had poor laboratory buildings (P1…P2). The findings of the observation and interview verified that the laboratory structures and furnishings in the research area’s schools were of low quality. Furthermore, according to the interviewees, the lack of a regular schedule for all sections (grades 9–12 in most schools) leads to overcrowding and conflicts with laboratory programs (P6). As a result, there is a limited amount of time for laboratory activities based on the schedule of each science discipline, which limits the amount of time that teachers and students can spend in the lab.

Additionally, the findings of the observation showed that laboratory equipment, including tables, cabinets, shelves, sinks, and other items, was completely missing from certain schools and improperly set up in other secondary schools within the study region. This implies that the secondary school labs being examined are not in good condition or meet the standards necessary to facilitate students’ meaningful learning.

Thus, the findings were in line with David and Emunumu (2018), who found that students were denied opportunities to profit from laboratories, even though they offer a variety of advantages, from providing a tangible basis for learning to serving as a foundation for science instruction.

Most responders had similar answers when asked if the school science labs had the chemicals, equipment, and reagents listed in the students’ textbooks. According to the information provided in the students’ textbooks, 57 (71.37%) of the teachers and 163 (77.62%) of the students said that their school laboratories were adequately stocked with chemicals, equipment, and reagents (table 4.2, item 3). Conversely, 47 (22.38%) of students and 24 (28.53%) of scientific professors responded that their school laboratories lacked the necessary chemicals, equipment, and reagents.

In a comparable way, school principals’ interview results showed that the study region lacked enough chemicals, reagents, equipment, and apparatus, which caused their school laboratories to do more than half of the activities most of the time. Therefore, there is a lack of practical activities to complement scientific theory in these institutions, which leaves science education lacking and prevents students from gaining the practical skills and experience that are crucial for determining their future. The absence of adequate laboratory supplies and equipment in the study schools is one of the obstacles to the execution of science lab activities.

Essentially, most chemicals and reagents have reached the end of their useful lives (expire), and schools lack a yearly purchase plan; instead, the majority of schools get donations from the sponsoring organizations.

Given that students are more likely to comprehend and remember what they see than what they hear, the results of this study tend to contradict Farombi’s (1998) theory in Yara (2010) that “seeing is believing” is the result of using laboratories in the teaching and learning of science and other science-related subjects. As a result, upgrading school labs improves the quality of science instruction. The implementation status of science lab activities in the study area’s secondary schools was seriously problematic, and as much as possible, concerned bodies or stakeholders needed to take immediate corrective action.

The respondents were questioned and interviewed regarding whether or not secondary schools had a set timetable for laboratory activity. Most respondents, 67 (82.72%) of scientific professors and 184 (87.62%) of students, responded as it was conducted in the opposite shift as make-up class, as indicated in table 3, item 4 above. However, none of the respondents stated that there was a regular schedule for laboratory activities, while 13 (16.7%) of professors and 66 (17.2%) of students responded that most study schools had no regular schedule at all.

The researcher’s document analysis results also supported the findings from questionnaires and interviews with various respondents, which showed that there was a complete lack of a regular laboratory schedule, inadequate reporting formats for laboratory activities, annual plans for laboratory activities created by science teachers, and insufficient laboratory manuals. Concerned bodies often paid little attention to the science lab activities implemented in the schools within the study area. As a result, all parties involved are accountable for raising the standard of education, especially in science, to satisfy our county’s 70:30 professional mix policies, which shows that the government has given science education the attention it deserves.

Therefore, it is clear from the results of the various respondents gathered and examined using various data collection tools that there was no set timetable for laboratory activities as stated in the students’ textbooks, which had a detrimental effect on how it was implemented in the study area. As a result, secondary school students in the study area had very little opportunity to participate in laboratory activities and primarily learnt theoretical material, which ran counter to Hofstein’s (2004) assertion that the core of science teaching and learning is a practical activity that involves students in inquiry, discovery, problem-solving, and investigation

### 4.2 Challenges deter the adequacy and utilization of laboratory facilities

The assessments of ranks of influences of factors that deter the implementation of laboratory activities are made. It is about whether or not a separate room for biology, chemistry, and physics laboratory work exists, the quality of science lab buildings and furniture, the laboratory’s current state in terms of having chemicals, equipment, and reagents as listed in the students’ textbook, and the timetable for lab sessions conducted in the study area are all covered in this section. It also tries to evaluate the lack of laboratory technicians for science courses, the extent to which they carry out laboratory exercises for each subject in accordance with the exercises found in students’ textbooks. It also examines the respondents’ level of satisfaction with the laboratory exercises carried out in their schools, and whether or not laboratory technicians and science teachers at secondary schools in the study area receive regular training. This part presents the views of science teachers and students ‘responses on the factors that affect laboratory activities according to their rank of severity in affecting the implementation of science laboratory activities in the study area.

According to **Table 2**, item 1, which discusses the lack of proper laboratory supplies, reagents, and equipment, 77.77% of science teachers and 73.80% of students ranked this as the most serious factor influencing laboratory activity in the research areas.

**Table 2.**
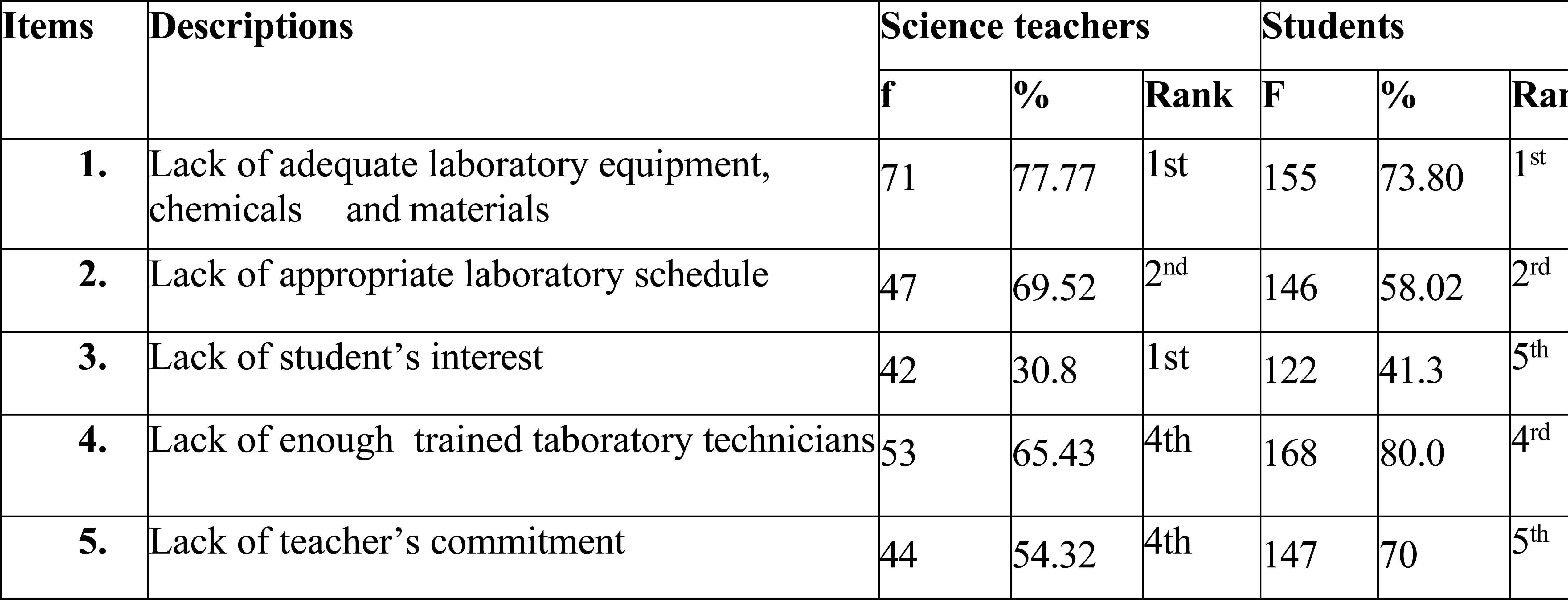
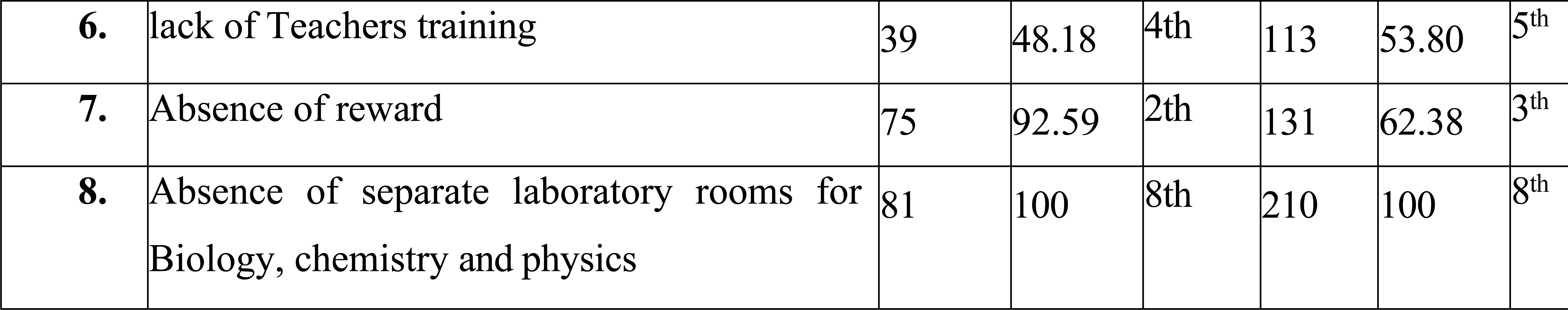
Rank of Laboratory Facilities and Other Factors that Affect Laboratory Activities.

| **Items** | **Descriptions** | **Science teachers** |  |  | **Students** |  |  |
|  |  | **f** | **%** | **Rank** | **F** | **%** | **Ra[illegible]** |
|---|---|---|---|---|---|---|---|
| **1.** | Lack of adequate laboratory equipment, chemicals and materials | 71 | 77.77 | 1st | 155 | 73.80 | 1<sup>st</sup> |
| **2.** | Lack of appropriate laboratory schedule | 47 | 69.52 | 2<sup>nd</sup> | 146 | 58.02 | 2<sup>rd</sup> |
| **3.** | Lack of student’s interest | 42 | 30.8 | 1st | 122 | 41.3 | 5<sup>th</sup> |
| **4.** | Lack of enough trained taboratory technicians | 53 | 65.43 | 4th | 168 | 80.0 | 4<sup>rd</sup> |
| **5.** | Lack of teacher’s commitment | 44 | 54.32 | 4th | 147 | 70 | 5<sup>th</sup> |
| **6.** | lack of Teachers training | 39 | 48.18 | 4th | 113 | 53.80 | 5<sup>th</sup> |
| **7.** | Absence of reward | 75 | 92.59 | 2th | 131 | 62.38 | 3<sup>th</sup> |
| **8.** | Absence of separate laboratory rooms for Biology, chemistry and physics | 81 | 100 | 8th | 210 | 100 | 8<sup>th</sup> |

In a comparable way, school principals’ interview results showed that the study region lacked enough chemicals, reagents, equipment, and apparatus, which caused their school laboratories to do more than half of the activities most of the time (P1…P6). Therefore, there is a lack of practical activities to complement scientific theory in these institutions, which leaves science education lacking and prevents students from gaining the practical skills and experience that are crucial for determining their future. The absence of adequate laboratory supplies and equipment in the study schools is one of the obstacles to the execution of science lab activities. Most chemicals and reagents have reached the end of their useful lives (expire), and schools lack a yearly purchase plan; instead, the majority of schools get donations from the sponsoring organizations. Observation data also confirmed that, in case of proper Ventilation, there are no fume hoods or exhaust systems to remove dangerous gases. There are no eyewash stations, fire extinguishers, first aid kits and safety showers. Gloves, goggles, face shields, lab coats, and other personal protective equipment (PPE) are lacking. In case of chemical storage, flammable chemicals, acids, bases, and oxidizers are not adequately placed in their compatibility manners. Also, no waste disposals designed for sharps, chemical or biological waste for human and environmental friendships. Similarly, equipments and instruments like analytical tools such as centrifuges, spectrophotometers, pH meters, and chromatography systems are absent. In case of heating and cooling equipment, ovens and chemical refrigerators are not available. The researcher also observed that for science, the laboratory work is full of challenging, chemical shortage, computer and other facility failure, no modern computer for simulation and other software oriented tasks. Teachers teach their students science with the methodology of history.

In the study area there is problem of laboratory schedule. In the study, 69.52% of science teachers and 58.02% of students placed item 2 in the same table, which deals with the absence of a suitable laboratory timetable/schedule, as the second factor influencing the execution of science laboratory activities.

The researcher’s document analysis results also supported the findings from various respondents, which showed that there was a complete lack of a regular laboratory schedule, inadequate reporting formats for laboratory activities, annual plans for laboratory activities created by science teachers, and insufficient laboratory manuals. According to the interviewees, the lack of a regular schedule for all sections (grades 9–12 in most schools) leads to overcrowding and conflicts with laboratory programs. As a result, there is a limited amount of time for laboratory activities based on the schedule of each science discipline, which limits the amount of time that teachers and students can spend in the lab.

The other deterring challenge of laboratory practice is related to students’ motivation and teachers’ commitments. In this regard, 30.8% of science teachers identified low student motivation as the top factor influencing the implementation of science laboratory activities in the study region, whereas 41.3% of students ranked it as the fifth factor. This suggests that the concern’s impact on the activity’s execution in the specific study region is of a medium intensity. Regarding the lack of dedication from teachers, 70% of students regarded it as the fifth important factor influencing the activity’s implementation, while 54.32% of teachers placed it as the fourth. In this regard one manifestation of teachers’ commitment is hygiene and cleanness. According to researcher observation, spills are not cleaned right away, and surfaces are not disinfected indicating there is not frequent cleaning schedule. In case of appropriate waste management, hazardous waste is disposed without being separated and in unsafe way for environment.

The shortage of trained laboratory technicians was an obstacle for proper implementation of laboratory activities. All respondents, including 65.43% of science teachers and 80% of students, ranked a shortage of laboratory technicians as the fourth important problem. This suggested that the execution of laboratory activities in the research area is negatively affected by a shortage of laboratory technicians.

The result from interview of secondary school supervisors (S1..S3) also indicated that it is hard to find qualified and experienced laboratory technicians in most secondary schools of the study area. There has been lack of trained laboratory technicians in the market as one reason for the absence of technicians in the school. This leads the laboratory work to be done by untrained teachers meaning that those teachers having no enough training and experiences in laboratory activities. As an interview respondent replied, since there is a shortage of the laboratory technicians in schools, they lose their diverse and demanding roles to implement science lab activities. They will not prepare resources for and giving technical support for science teachers in teaching of science practical work in their schools. They do not deserve their significant responsibilities for health and safety, first aid and training. As a result, the research investigator observes as there are not a laboratory technician instead they are science teachers and they do the laboratory activities as an agent (rep) by rotation or terms with their staffs. Students and employees do not receive regular safety training on how to handle chemicals, equipment, and emergencies. As a result, the science laboratories in the locations under study are poorly designed, which makes it difficult to do experiments effectively, accurately, and safely. This leads to the accumulation of outdated or expired laboratory chemicals in the laboratory rooms due to the lack of trained laboratory technicians.

Additionally, all respondent gave the lack of distinct lab spaces for physics, chemistry, and biology at an 8th and the last rank, indicating that there are no issues with having separate lab spaces (P2, S3). The researcher’s observational results also verified that all of the schools in the study area had distinct laboratory spaces for the three science courses, and that various departments practiced in their respective labs. However, most school administrators who participated in the interview said that their laboratory buildings and furniture were of poor quality, and that some schools had poor laboratory buildings. The findings of the observation and interview verified that the laboratory structures and furnishings in the research area’s schools were of low quality. The laboratories design and layout are with insufficient space/workstations for emergency exits and mobility. And neither hardened concrete nor epoxy are present in case of chemical-resistant and non-slip flooring. Also, the Laboratory Benches surfaces (such as epoxy resin or stainless steel) are not resistant to heat or chemicals.

## 5. Discussion of the study

The study discusses the results of the basic research questions using both quantitative and qualitative results in relation to relevant literature, including empirical studies and policy documents. It focused to address the availability and adequacy of facilities laboratories facilities and the challenges deterring laboratory practices. The result confirmed that laboratory activities faced challenges associated with lack of laboratory chemical, equipment and materials. The existence of appropriate laboratory schedule was also the obstacle for implementation. Similarly, lack of student’s interest and teacher’s commitment, lack of enough laboratory technicians, lack of teachers training, absence of reward, and absence of separate laboratory rooms for Biology, Chemistry and Physics in their respective rank were challenges that hinder adequate laboratory activities.

The results of the various respondents gathered and examined using various data collection tools that there was no set timetable for laboratory activities as stated in the students’ textbooks, which had a detrimental effect on how it was implemented in the study area. As a result, secondary school students in the study area had very little opportunity to participate in laboratory activities and primarily learnt theoretical material, which ran counter to Shivolo et al. (2024) assertion that the core of science teaching and learning is a practical activity that involves students in inquiry, discovery, problem-solving, and investigation. Similarly, concerned bodies often paid little attention to the science lab activities implemented in the schools within the study area. As a result, all parties involved are accountable for raising the standard of education, especially in science, to satisfy our county’s STEM initiation policies, which shows that the government has given science education the attention it deserves (Zengele et al., 2014).

Laboratory activities didn’t supported by laboratory technicians in secondary schools of the study area due to the lack of laboratory technicians and which is agreed with Kelkay (2023) that suggested “If there is no practice either individually or in a group all what have been learnt become inert knowledge.

The data from the observation showed that laboratory equipment, including tables, cabinets, shelves, sinks, and other items, was completely missing from certain schools and improperly set up in other secondary schools. The secondary school labs were not meets the standards necessary to facilitate students’ meaningful learning. The findings were in line with scholars’ idea who found that students were denied opportunities to profit from laboratories. Even though they offer, a variety of advantages, from providing a tangible basis for learning to serving as a foundation for science instruction they denied the opportunities (Mosa,2022; Kelkay,2023).

Given that students are more likely to comprehend and remember what they see than what they hear, the results of this study tend to contradict Alema et al.(2024) that “seeing is believing” is the result of using laboratories in the teaching and learning of science and other science-related subjects. Consequently, it was acknowledged that the facilities for teaching science at the secondary and upper secondary school levels are inadequate (Dahar, 2011; Umukoro&Sobowale, 2023).

As a result, upgrading school labs improves the quality of science instruction. The implementation status of science lab activities in the study area’s secondary schools was seriously problematic, and as much as possible, concerned bodies or stakeholders needed to take immediate corrective action

## 6. Conclusion and recommendations’

### 6.1 Conclusion

One thematic area of the aggregated research on quality of secondary education was conducted to evaluate the state of secondary school science lab activities in terms of separate lab rooms, lab chemicals and equipment, lab technicians, and other factors influencing the execution of laboratory activities. Laboratory activities are one of the most significant teaching and learning processes. They are interactive and dynamic, requiring students to participate in the observation or manipulation of actual materials and objects. Practice is said to be the key to mastering the science field since without it, it is easy for students to forget what they have acquired. Examining how science lab activities can enhance teaching and learning and the standard of scientific education in the study area was necessary for this reason. According to their severity level, the following major factors influence the implementation of science laboratory activities were inadequate laboratory supplies, chemicals, and equipment; an inappropriate laboratory schedule; a lack of student interest; teachers’ lack of training; a lack of rewards; a lack of dedication from teachers; and a shortage of laboratory technicians. This will have an implication that the implementation of science lab activities in the study area’s secondary schools was at a poor level, with laboratory activities failing to sufficiently support the science teaching and learning process. Therefore, it is challenging to perform science laboratory activities in secondary schools in the study region in the current state unless the difficulties are overcome, and it is also challenging for students to obtain practical understanding of science.

### 6.2 Recommendations

The results of the study, demonstrated that the inefficiency of the laboratory-based scientific teaching and learning process. Crucially, there are significant differences between a realistic concept and practical science education and learning. Closing the gap between actual science teaching and learning and laboratory activities is therefore necessary to achieve scientific literacy for people. This can be done by offering practical suggestions to solve the limiting issues that prevent the execution of science laboratory activities. Consequently, the following suggestions were sent out in light of the study’s findings and conclusions. There is a need of scientific instruction more practical, secondary school teachers in the study area should combine lectures with hands-on demonstrations and a variety of laboratory exercises. The Amhara regional education bureau, the minister of education, Debre Tabor University, and the zonal education offices should provide training for scientific instructors, lab technicians, and school principals. It was necessary for school administrators and Woreda education officers to encourage science instructors and laboratory technicians to put in more effort in laboratory exercises and activities. The minister of education should pay particular attention to allocating resources for chemicals, lab equipment, and lab classroom buildings. The education officers of Woreda and the City should hire more laboratory technicians. Secondary school supervisors and principals should be expected to keep an eye on and assess laboratory activity practices. School principals should establish regular timetables and schedules for laboratory activities. There is a need to allocate enough funds that should be set up by cities and Woredas education offices to construct standardized, well-equipped, and distinct lab spaces for the three science courses.

## Confidentiality and Ethical Consideration

In the research, to ensure confidentiality throughout the process, the respondent was identified through numbers and letters; nothing they discussed was told to anyone other than the researchers, and the interview took place in a private, quiet room away from any other professionals within the school’s setting. Once the data had been collected from the interview, as a guarantee for absolute anonymity and reduce pressure on participants, raw data and transcripts were organized using unique alphanumeric codes (e.g., P1 for Principal 1 and S1 for supervisor 1).

With regard to the required ethics, there were many issues, including informed consent and the welfare, protection, and privacy of the participants. Although this research does not have any intervention that appears to impact the respondents directly, the research needs to be prepared for any emotional consequences such as anxiety or distress; therefore, freely telling of the objective of the study was done. Another ethical consideration in interview studies is that the aspects of good interviewing, such as building trust and rapport, might be the factors that make it hard for participants to refuse or to withdraw (Kamanzi& Romania, 2019; Green et al., 2025).In this regard, the researchers utilized process consent by verbally reaffirming the voluntary nature of the study at multiple intervals. Ethical clearance and protocol approval for this study were granted by the established ethical committee in the research and publication directorate office of Debre Tabor University (*Ref. No.: DTU/G/006/2024/ Approval Date: January 15, 2024). The study was started on15 January, 2024 and ends on 3, January, 2025 within one year*.

## References

Alema, B. G., Tesfamariam, G. M., Berhe, G. G., & Gebretsadik, T. T. (2024). Practices and challenges in implementing chemistry laboratory work in secondary schools: A review. African Journal of Chemical Education, 14(2), 31–60. https://www.ajol.info/index.php/ajce/article/view/272353

Ayenigbara, G. O., & Seidu, Y. H. (2017). Factors militating against quality of academic performance of secondary school students: a case study of secondary school student in Ondo State, Nigeria. International Journal of Advance Research (IJAR), 5(2), 2179–2184. DOI:10.21474/IJAR01/3393

Berhe, G. G., Tesfemariam, G. M., & Weldemichae, G. H. (2024). Challenges for effective teaching of chemistry in secondary schools of developing countries: A review. African Journal of Chemical Education, 14(2), 61–100. https://www.ajol.info/index.php/ajce/article/view/272356

Bugarso, J. M. S., Cabantugan, R. E., Que-ann, D. T., & Malaco, A. C. (2021). Students’ learning experiences and preference in performing science experiments using hands-on and virtual laboratory. Indonesian Journal of Teaching in Science, 1(2), 147–152. DOI: 10.17509/ijotis.v1i2.41122

Caballes, M. E. J., Pedrita, N. J. C., Villaren, J. M., & Diquito, T. J. A. (2024). Status of science laboratories in secondary basic education public schools in the Division of Davao Del Sur, Philippines. American Journal of Interdisciplinary Research and Innovation, 3(1), 45–54. DOI: 10.54536/ajiri.v3i1.2495

Chala, A. A. (2019). Practice and challenges facing practical work implementation in Natural Science subjects at secondary schools. Practice, 10(31), 1–17. DOI: 10.7176/JEP/10-31-01

Chapman, D. W., & Adams, D. K. (2002). The quality of education: Dimensions and strategies. Hong Kong: Asian Development Bank.

Christensen, L. B., Johnson, B., Turner, L. A., & Christensen, L. B. (2011). Research methods, (3rd ed.). Sage Publications

Creswell, J. W. (2015). A concise introduction to mixed methods research. Sage Publications.

Creswell, J. W., & Plano Clark, V. L. (2018). Designing and Conducting Mixed Methods Research (3rd ed.). Thousand Oaks, CA: SAGE.

Daba, T. M., & Anbesaw, M. S. (2016). Factors affecting implementation of practical activities in science education in some selected secondary and preparatory schools of Afar Region, North East Ethiopia. International Journal of Environmental and Science Education, 11(12), 5438–5452.

Dahar, M. A. (2011). Relationship between the school resource inputs and academic achievement of students at secondary level in Pakistan (Doctoral dissertation, INTERNATIONAL ISLAMIC UNIVERSITY ISLAMABAD).

David, E. C., & Emunemu, B. O. (2018). Availability of Physical and Instructional Facilities and Its Impact on Student Learning Outcome in Public Secondary Schools in Ogun State, Nigeria. African Journal of Educational Management, 19(2), 87–100.

Dufera, D. (2006). Prospects and challenges of Achieving the Millennium Development Educational goals in Ethiopia: where does Ethiopia stand on EFA goals?. The Ethiopian Journal of Education, 26(2), 25–55. https://ejol.aau.edu.et/index.php/EJE/article/view/353

Gomes, J., & Fleer, M. (2020). Is science really everywhere? Teachers’ perspectives on science learning possibilities in the preschool environment. Research in Science Education, 50(5), 1961–1989. 10.1007/s11165-018-9760-5

Grau Callizo, I. (2025, July). The right to education in a pluralistic world: balancing the pluralistic approach of the right to education and minimum requirements. In Frontiers in Education (Vol. 10, p. 1616074). Frontiers Media SA. DOI:10.3389/feduc.2025.1616074

Hamidu, M. Y., Ibrahim, A. I., & Mohammed, A. (2014). The use of laboratory method in teaching secondary school students: A key to improving the quality of education. International Journal of Scientific & Engineering Research, 5(9), 81–86.

Herold, F. (2019). Shulman, or Shulman and Shulman? How communities and contexts affect the development of pre-service teachers’ subject knowledge. Teacher development, 23(4), 488–505. DOI:10.1080/13664530.2019.1637773

Kelkay, A. D. (2023). Quality secondary education: Principals, teachers and students’ understanding in Ethiopia. Cogent Education, 10(1), 2188978 10.1080/2331186X.2023.2188978

Kothari, C. R. (2004). Research methodology: Methods and techniques. New Age International.

Leite, L., & Dourado, L. (2013). Laboratory activities, science education and problem-solving skills. Procedia-Social and Behavioral Sciences, 106, 1677–1686. 10.1016/j.sbspro.2013.12.190

Mazibuko, S. P. (2003). The role of the school principal in the implementation of outcomes-based education in KwaMashu schools. University of South Africa (South Africa).

McMillan, J. H., & Schumacher, S. (2010). Research in education: Evidence-based inquiry. https://www.pearson.com/us/higher-education/program/Mc-Millan-Research-in-Education-Evidence-Based-Inquiry-7th-Edition/PGM153294.html

Mosa, M.(2022). Assessment of factors affecting implementation of practical activities in Gondar zuriaworeda secondary schools, Central Gondar zone, Northwest Ethiopia (Doctoral dissertation, Ambo University). 10.1016/j.heliyon.2022.e11726

Musengimana, J., Kampire, E., & Ntawiha, P. (2021). Investigation of most commonly used instructional methods in teaching chemistry: Rwandan lower secondary schools. International Journal of Learning, Teaching and Educational Research, 20(7), 241–261. 10.26803/ijlter.20.7.14

Ndede-Amadi, A. (2013). Information systems education in Kenya: Students’ specialization choice trends (a case study of Kenya Polytechnic University College). International Journal of Education and Development Using ICT, 9(3).

Ndihokubwayo, K. (2017). Investigating the status and barriers of science laboratory activities in Rwandan teacher training colleges towards improvisation practice. Rwandan Journal of Education, 4(1), 47–54.

Ogunmade, T. O. (2005). The status and quality of secondary science teaching and learning in Lagos State, Nigeria. https://ro.ecu.edu.au/theses/86

Pareek, R. B. (2019). An assessment of availability and utilization of laboratory facilities for teaching science at secondary level. Science Education International, 30(1). DOI:10.33828/sei.v30.i1.9

Pikilnyak, A. V., Stetsenko, N. M., Stetsenko, V. P., Bondarenko, T. V., & Tkachuk, H. V. (2021, March). Comparative analysis of online dictionaries in the context of the digital transformation of education. In CTE Workshop Proceedings (Vol. 8, pp. 70–81). DOI:10.55056/cte.204

Pozuelo-Muñoz, J., Calvo-Zueco, E., Sánchez-Sánchez, E., & Cascarosa-Salillas, E. (2023). Science skills development through problem-based learning in secondary education. Education Sciences, 13(11), 1096. DOI:10.3390/educsci13111096

Sherif, Y. (2020). Education Is a Fundamental Human Right and the Priority of the 21st Century. Global Issues, 9.

Shivolo, T., & Mokiwa, H. O. (2024).Secondary school teachers’ conceptions of teaching science practical work through inquiry-based instruction. Journal of Education in Science, Environment and Health, 10(2), 120–139. DOI:10.55549/jeseh.693

Supriyatman, S., Kade, A., Darmadi, I. W., Miftah, M., Supriyadi, S., & Ismail, I. (2024). Competence of junior high schools’ science teachers in implementing laboratory teaching: A case study on Palu, Centre Celebes. Jurnal Penelitian Pendidikan IPA, 10(6), 3114–3122. DOI:10.29303/jppipa.v10i6.7510

Takaya, K. (2013). From early Bruner to later Bruner. In Jerome Bruner: Developing a Sense of the Possible (pp. 33–45). Dordrecht: Springer Netherlands. DOI 10.1007/978-94-007-6781-2

Tenaw, Y. A. (2015). Effective strategies for teaching chemistry. International Journal of Education Research and Reviews, 3(3), 78–84.

Tytler, R. (2007). Re-imagining science education: Engaging students in science for Australia’s future. Teaching Science, 53(4), 14–17.

Umukoro, O. S., & Sobowale, O. F. (2023).Quality of school facility and academic success among science-based students in Eti-Osa Local Government Area, Lagos State, Nigeria. Journal of South African Democratic Teachers Union (JSADTU), 2(2), 10–20.

Yamane, T. (1967). Statistics: An introductory analysis (2nd ed.). Harper and Row.

Zengele, A. G., & Alemayehu, B. (2016). The Status of Secondary School Science Laboratory Activities for Quality Education in Case of Wolaita Zone, Southern Ethiopia. Journal of Education and Practice, 7(31), 1–11.

